# A signaling-informed sequence-to-function model predicts STAT-specific regulatory logic

**DOI:** 10.64898/2026.12.13.773671

**Authors:** Anamarie R. Martinez-Turak, Yaxuan Yang, Ali Tuğrul Balcı, Caroline I. Larkin, James R. Faeder, Maria Chikina, Rachel A. Gottschalk

## Abstract

Cells interpret dynamic signaling inputs to produce context-specific gene expression, but the gene-level decoding of signaling remains poorly understood. In the case of cytokine signaling, diverse ligands activate overlapping pathways, including signal transducer and activator of transcription (STAT) transcription factors, yet drive distinct gene programs. Here, we present a signaling-informed sequence-to-function (S2F) model that predicts cytokine-induced gene expression from DNA sequence and signaling dynamics. Adding signaling information improved per-gene predictions for genes in held-out conditions compared with a sequence-only model and model attributions highlighted STAT motif-containing sequences (STAT seqlets) that coincided with experimentally observed STAT3 binding. The sequence features prioritized by the model varied across cytokine conditions, and perturbing signaling inputs in the model showed that STAT seqlets differ in the signals they depend on, with ISRE and NF-***κ***B motifs flanking STAT seqlets that depend on p-STAT1 and p65/p-p38, respectively, consistent with known biology, while motifs enriched at p-STAT3-dependent STAT seqlets point to less well-characterized candidate regulators. Together, these results show that signaling-informed S2F models can reveal the sequence basis of response specificity, providing a general framework for linking signaling dynamics to gene regulation.

## Introduction

Cells translate diverse extracellular signals into distinct gene expression responses,^1^ but how they decode these inputs remains poorly understood, limiting our ability to predict stimulus-response relationships. This problem is especially apparent for pleiotropic transcription factors (TFs) that act downstream of many stimuli yet drive context-specific gene programs.^2^ For cytokines, dozens of diverse inputs activate a small number of overlapping STAT transcription factors.^3^ STAT signaling dynamics, together with stimulus-specific post-translational modification states and binding partners, can shape the subsets of genes transcribed,^2^ yet our understanding of context-specific STAT function remains limited. Understanding how signaling dynamics are decoded at the level of individual genes is central to explaining the specificity and diversity of STAT function, making cytokine signaling an ideal system in which to develop and test approaches for linking signaling to stimulus-specific gene expression and mechanisms that support this decoding.

At the level of individual genes, regulatory DNA encodes how cytokine signals are translated into transcriptional responses.^4^ Biochemical signaling events alter TF activity,^5^ which regulates gene expression through binding of TFs and cooperating factors to sites in promoters and enhancers.^6^ For example, STAT1 homodimers recognize gamma-activated sequence (GAS) elements,^7^ while ISGF3, a complex of STAT1, STAT2, and IRF9, recognizes interferon-stimulated response elements (ISREs).^8^ The binding sites available at each gene, along with differences in the sequence, spacing, and arrangement of these sites can help explain why the same signal can elicit distinct responses from different genes.^9,10^ Yet, the converse is also true: a single gene, with a fixed regulatory sequence, can respond differently to different stimuli,^11^ so stimulus-specific responses must depend on what information the signal itself carries.

Advances in deep learning have transformed our ability to model gene regulation directly from DNA sequence. Sequence-to-function (S2F) models such as Enformer,^12^ Borzoi,^13^ and AlphaGenome^14^ use varying lengths of DNA sequence to predict gene expression, chromatin accessibility, and TF binding, demonstrating that non-coding DNA contains rich information predictive of regulatory activity. Analysis of these models has identified sequence features that contribute to the model predictions, including TF motifs, and in some cases, the rules governing their spacing and arrangement,^15^ which are the same features that shape how genes respond to signals. Trained on thousands of genomic tracks, these models can generate predictions for the same sequence across the cell types, tissues, and states represented in their training data.^12–14^ However, their predictions capture differences across these contexts through specific output tracks, without representing the dynamics of upstream signaling events induced by extracellular stimuli.

Signaling studies and S2F models have so far addressed complementary halves of the same problem. Signaling studies have shown that the timing and combination of pathway activities can shape transcriptional responses,^16,17^ but not how that information is interpreted by the regulatory sequence of each gene. S2F models, in turn, have learned the sequence features that determine gene regulation,^13,15^ but not how those features are used differently depending on the signals a cell receives. Connecting the two requires a model that takes both as input. Because signaling trajectories capture what distinguishes one stimulus from another, we reasoned that they could provide the condition-specific information a sequence model needs to predict how each gene responds.

Here, we developed a signaling-informed S2F model that combines DNA sequence with simulated signaling trajectories to predict cytokine-induced gene expression. We applied this approach to primary mouse bone marrow-derived macrophages (BMDMs) stimulated with individual cytokines and combinations. The model uses signaling trajectories to modulate sequence features learned by a pretrained sequence model, allowing the same regulatory sequence to be interpreted differently in each signaling context. Because conditions are represented by their signaling dynamics rather than as separate outputs, the model can predict transcriptional responses to cytokine conditions it did not encounter during training. With this framework, we can perturb individual signaling inputs to identify which genes and which regulatory sequence features depend on specific signals. Together, these results establish a framework for linking signaling dynamics to the regulatory sequence features that interpret them.

## Results

### Cytokine signaling produces condition-specific signaling dynamics and transcriptional responses

To model context specific STAT signaling and function, we selected three cytokines known to engage STAT1 and STAT3 to varying degrees (interleukin (IL)-6, IL-10, and interferon-***β*** (IFN)) and stimulated bone marrow-derived macrophages (BMDMs) with these cytokines, alone and in combination with tumor necrosis factor-***α*** (TNF), a strong activator of NF-***κ***B and mitogen-activated protein kinase (MAPK) pathways. Both NF-***κ***B and MAPK pathways interact with STAT signaling to regulate shared target genes,^18,19^ and thus co-stimulation introduces additional variation in signaling and gene regulatory mechanisms. We used immunofluorescence (IF) to quantify four signaling intermediates at nine timepoints over 90 minutes of stimulation: phosphorylated STAT1 and STAT3 (p-STAT1, p-STAT3), nuclear p65, and phosphorylated p38 (p-p38) (**Fig. 1A, B**). Leveraging these single-cell discrete time point measurements, for each signaling readout we fit a gamma pulse function with a sustained baseline to the mode of the nuclear intensity at each time point and then captured cell-to-cell variability by simulating 1,000 trajectories following the fitted curve, scaled to match the distribution of the measured cells. The simulated trajectories reproduced the timing and magnitude of the measured responses and served as signaling inputs for signaling-informed S2F models, detailed below.

**Figure 1:**
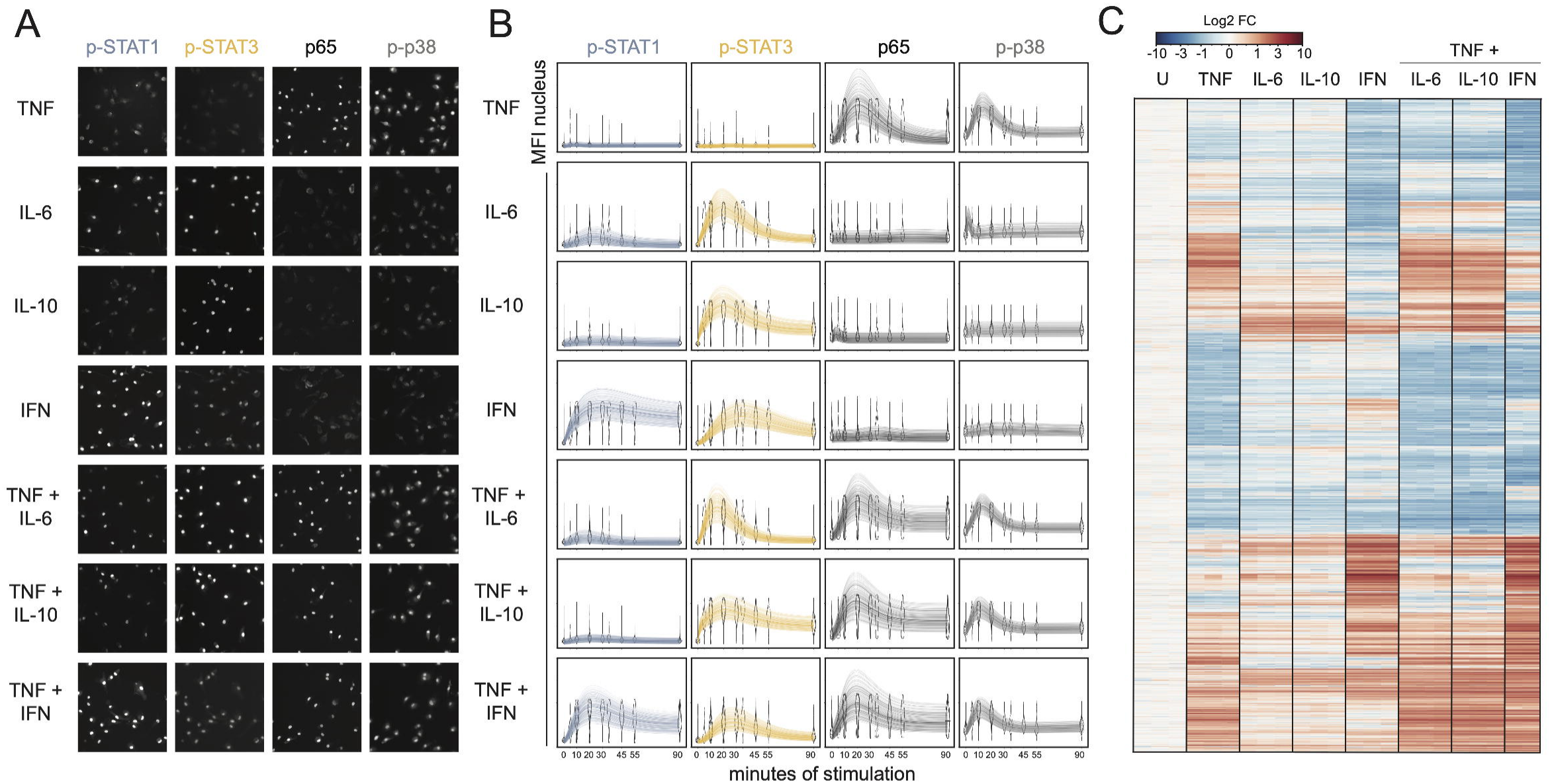
Cytokine signaling produces condition-specific signaling dynamics and transcriptional responses. A. Representative immunofluorescence (IF) images of p-STAT1, p-STAT3, p65, and p-p38 in BMDMs stimulated with 10ng/mL of TNF, IL-6, IL-10, IFN alone, or in combination with TNF. Figures shown here are at 20 minutes of stimulation. B. Nuclear intensity of p-STAT1 (blue), p-STAT3 (yellow), p65 NF-***κ***B (dark grey), and p-p38 MAPK (light grey) over 90 minutes of stimulation for each cytokine condition. Black violin outlines show the measured single-cell distributions at each time point from two independent experiments (solid: experiment 1, dashed: experiment 2), with both replicates of each experiment overlaid. Colored lines show the simulated trajectories, generated by fitting a gamma pulse function with a sustained baseline at each time point and scaling the fitted curve by a factor matched to the measured variability in the distribution. For each condition, 1,000 trajectories were simulated, shown are 300 randomly sampled trajectories from the middle 90^th^ percentile. Bold lines indicate the median simulated trajectory. MFI values are normalized to the maximum mean response observed across all conditions per antibody and replicate. C. Hierarchical clustering of differentially expressed genes (DEGs) in at least one cytokine condition after 2h of stimulation. Values are ***log*_2_** fold changes relative to the mean of the unstimulated replicates. Columns are biological replicates (three per condition; two for TNF+IFN).

The four cytokines used produced distinct signaling patterns that were largely consistent with previous reports. TNF induced transient p65 nuclear translocation and p38 phosphorylation with similar dynamics,^20^ peaking around 20 min, with little STAT phosphorylation. IL-6 and IL-10 both induced a rapid and robust p-STAT3 response^17^; IL-10 produced a more sustained p-STAT3 response while IL-6 stimulation also resulted in modest STAT1 phosphorylation. Finally, IFN activated strong p-STAT1^21^ coincident with p-STAT3 that demonstrated delayed kinetics compared to IL-10 and IL-6. The co-stimulation conditions largely retained the signaling of each cytokine individually at early timepoints, though addition of TNF reduced STAT activity at late timepoints in a cytokine dependent manner **(Fig. S1A)**. We performed RNA-seq on BMDMs stimulated with the same cytokine conditions, measuring gene expression after 2 hours, a time point that captures strong cytokine-induced responses in BMDMs^17^ (**Fig. 1C**). Across the seven conditions, 6,510 genes were differentially expressed in at least one condition, relative to the unstimulated control cells. Hierarchical clustering revealed both sets of genes with common responses to cytokine, being upregulated or downregulated across conditions, and genes with a high degree of cytokine specificity. In the combination conditions, expression changes at 2 hours were largely additive: the log fold change in each combination was well predicted by the sum of the log fold changes of its component cytokines **(Fig. S1B)**. Together, these data show that cytokines produce condition specific signaling dynamics and transcriptional responses, providing a basis for systematically investigating how signaling information is decoded at the level of gene expression responses.

### A signaling-informed S2F model generates cytokine-specific regulatory sequence representations

We developed a signaling-informed S2F model that inputs DNA sequence with signaling trajectories to predict stimulus-induced gene expression in response to unseen cytokine stimulation conditions (**Fig. 2A**). For each gene, a 16,384 base pair (bp) DNA sequence centered on the transcription start site (TSS) was encoded using the pretrained Borzoi^13^ model, finetuned with low-rank adaptation (LoRA^22^). Borzoi was selected as the pretrained S2F model because it predicts RNA-seq coverage from human and mouse genomic sequences, its convolutional layers capture local sequence features relevant to gene expression, and because it can be efficiently fine-tuned. The sequence embedding was used to predict baseline expression, while a signaling-informed sequence embedding was used to predict the cytokine-induced fold change.

**Figure 2:**
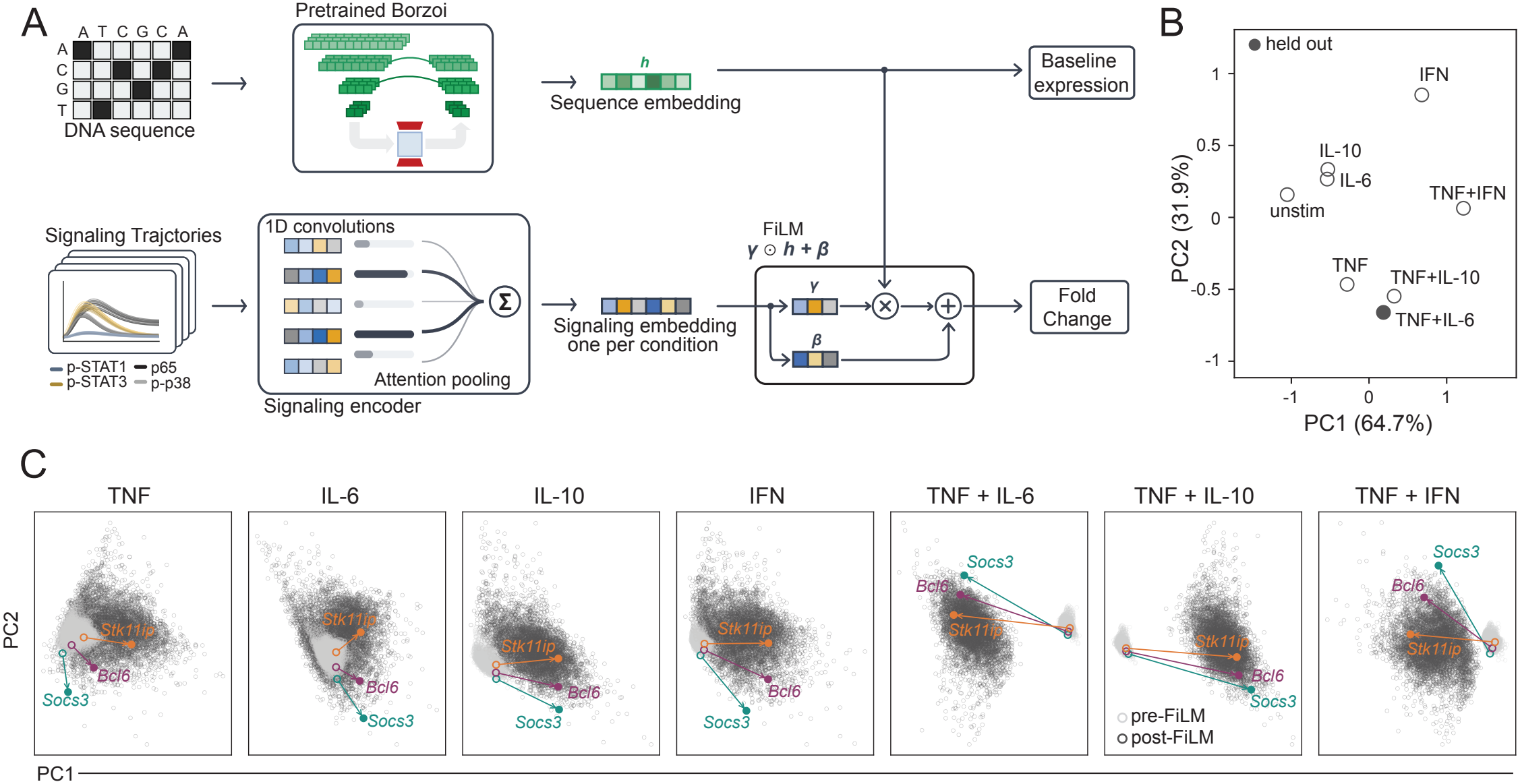
A signaling-informed S2F model generates cytokine-specific regulatory sequence representations. A. The signaling-informed S2F model architecture. For each gene, a one-hot encoded 16,384 bp DNA sequence centered on the TSS is encoded by the pretrained Borzoi model, with LoRA used to finetune the attention block. The resulting sequence embedding is used to predict baseline (unstimulated) expression. For each cytokine condition, simulated signaling trajectories for p-STAT1, p-STAT3, p65, and p-p38 are encoded for each set individually, through a shared stack of 1D convolutions, followed by attention pooling to generate a single signaling embedding per condition. The signaling embedding modulates the sequence embedding through FiLM to predict each gene’s log fold change (2h) relative to the unstimulated baseline. B. PCA of the signaling embeddings from the model tested on TNF+IL-6. Each point represents one of the seven cytokine conditions or the unstimulated control, and the filled circle is the held-out condition, not seen during training. C. PCA of sequence embeddings for DEGs, pre-FiLM (light grey) and post-FiLM (dark grey) modulation with the held-out cytokine’s signaling embedding. Each column represents a separately trained model with the indicated cytokine condition held out of training. Highlighted genes are shown pre-FiLM (open circle) and post-FiLM (filled circle), with an arrow showing the change in their sequence representation.

Dynamic trajectories contain information about both the magnitude and timing of signaling and our previous work demonstrated that late STAT3 activity was predictive of cytokine-specific gene expression,^17^ comparing IL-6 and IL-10, which both drive a strong STAT3 response. We therefore represent each condition by a full fitted signaling time course for p-STAT1, p-STAT3, nuclear p65, and p-p38, without reducing it to a summary statistic. This is a deliberate choice that provides a common interface to trajectories generated from general mechanistic models. Comparable continuous trajectories could be fitted to measurements from various assays, such as IF, flow cytometry, Western blotting, or live cell imaging. Simulated trajectories were encoded using one-dimensional convolutional layers and attention pooling to generate a single signaling representation for each cytokine condition.

To assess whether the signaling encoder captured relationships among cytokine conditions, we used principal component analysis (PCA) of the signaling embeddings and observed that cytokine conditions organized according to similarities in their signaling dynamics (**Fig. 2B**). IL-6 and IL-10, which have STAT3 dominant responses, occupied nearby regions of the embedding space. We also noted that the TNF containing conditions, all inducing a strong p65 and p-p38 response, grouped together, and within this group, the IL-6 and IL-10 co-stimulations again appeared close together. This relationship is shown for the model with TNF+IL-6 held out of training, but similar relationships were observed across models for the remaining held out conditions **(Fig. S2A)**. This model architecture produces one sequence embedding per gene and one signaling embedding per condition. Signaling and sequence embeddings were combined using feature-wise linear modulation (FiLM^23^), which scales and shifts sequence features according to the signaling context. To visualize whether signaling representations alter how the model represents regulatory sequence, we compared sequence embeddings pre- and post-FiLM modulation (**Fig. 2C**). Pre-FiLM, each gene was represented solely by its DNA sequence, whereas post-FiLM, its representation additionally reflected the signaling context of the held-out cytokine condition. Across each condition, the pre- and post-FiLM representations formed distinct distributions, with the TNF containing co-stimulation conditions showing the greatest separation. Thus, the model learned representations of cytokine signaling and used them to generate signaling-informed embeddings of regulatory DNA sequence in order to predict the transcriptional response to unseen cytokine conditions.

### Signaling dynamics improve prediction of cytokine-induced transcriptional response

To evaluate the predictive performance of the signaling-informed model, we compared the measured and predicted fold change for differentially expressed genes (DEGs) using a leave-one-condition-out strategy. Seven models were independently trained, with each cytokine stimulation condition withheld from one model and used as its unseen test condition. Because the signaling condition was withheld during training, all predictions required the model to generalize to an unseen cytokine signaling context. We evaluated performance separately for genes whose sequences were previously seen during training and genes for which both the sequence and signaling conditions were never seen, allowing us to distinguish generalization to a new signaling context from generalization to both a new signaling context and a new regulatory context. Across all held-out conditions, predicted fold changes were positively correlated with measured fold changes for both hold outs, where the IL-10 condition had the weakest performance (**Fig. 3A; Fig. S3A**). Overall, the model generalized to unseen cytokine stimulation conditions and could predict transcriptional responses for previously unseen regulatory sequences.

**Figure 3:**
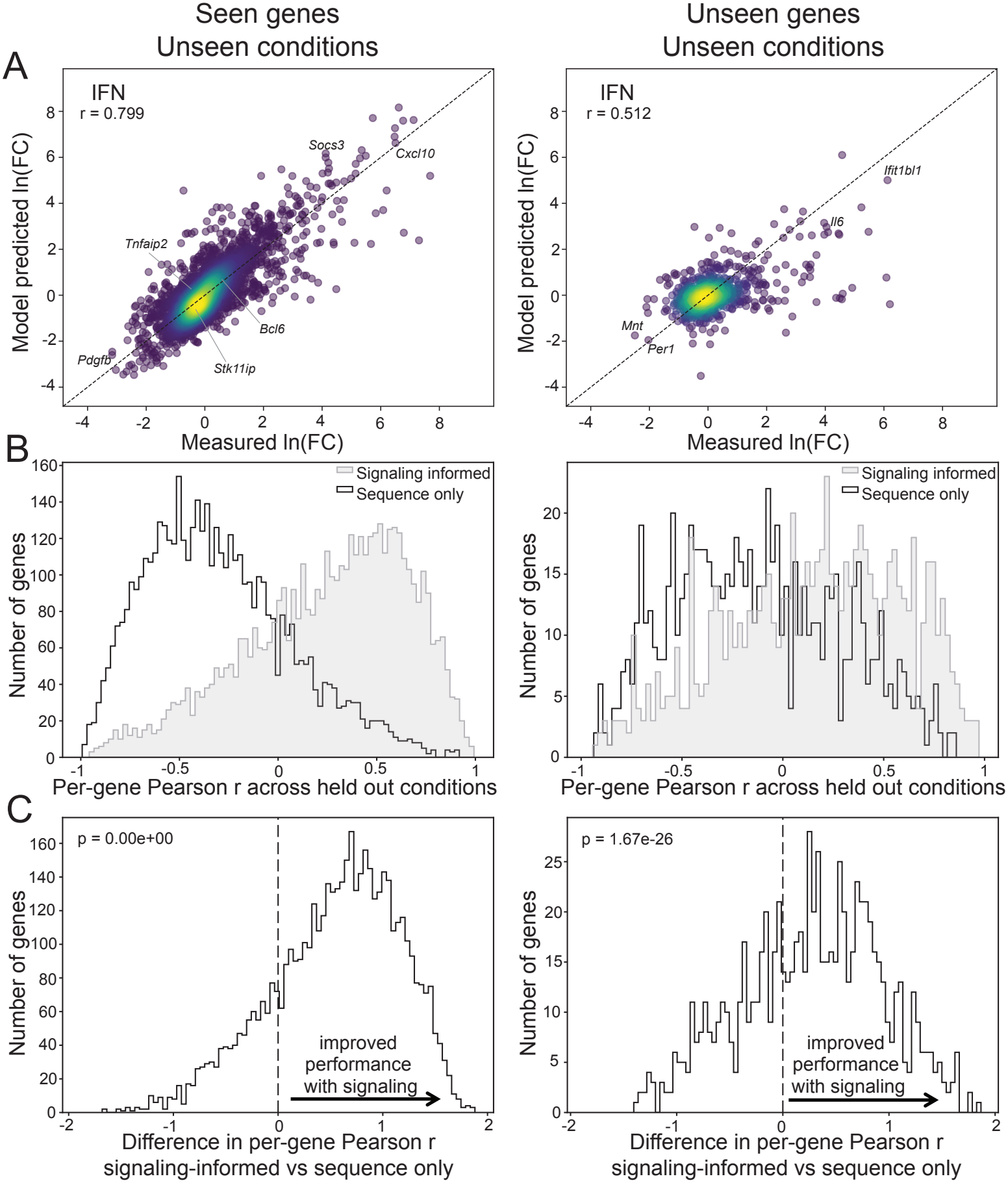
Signaling dynamics improve prediction of cytokine-induced transcriptional response. All analyses are restricted to DEGs. Left and right columns show genes with sequences seen and unseen during training, respectively. For both gene splits, predictions for each cytokine condition were generated by a model that had never seen that condition’s signaling input. A. Measured versus predicted **ln *FC***, for held out IFN condition. Each point represents one gene and is colored by point density. The Pearson r is calculated across genes in each panel. B. Distribution of gene-wise performance, for the signaling-informed model (grey) and the sequence only baseline (black outline). For each gene, r values were calculated between measured and predicted **ln *FC*** across the seven held out conditions. C. Difference in the per-gene Pearson r between the signaling-informed and sequence only models in B (Δ***r*** = signaling-informed minus sequence only). Positive values indicate genes whose cross condition predictions improve when signaling information is included. The Wilcoxon signed-rank test (paired, two-sided, against zero) are shown.

To understand gene-level sensitivity to signaling information, we calculated the Pearson correlation between the measured and predicted fold changes across the seven held-out cytokine conditions (**Fig. 3B**). To determine how predictive performance compared to regulatory sequence alone, we compared the signaling-informed model with a sequence-only model trained without signaling inputs. The distribution of per-gene correlations was shifted toward higher values for the signaling-informed model compared with the sequence only baseline, demonstrating that signaling information improves gene level prediction across cytokine contexts. To assess whether the improvement in predictive performance was broadly distributed across genes or driven by a small subset, we calculated the difference in per-gene correlation between the signaling-informed and sequence only models (Δ***r*** = ***r_signaling informed_*** − ***r_sequence only_***) (**Fig. 3C**), such that positive Δ***r*** values indicate improved prediction when signaling information is included. The distribution of Δ***r*** was strongly shifted towards positive values, with the majority of genes showing improved predictive performance when signaling information was included, though more variation was observed for prediction of unseen genes. Together, these results demonstrate that incorporating signaling dynamics improves prediction of cytokine-induced transcriptional responses across genes and enables the model to generalize to previously unseen signaling contexts.

### Signaling ablations identify gene-specific dependencies on signaling information

Genes vary in how they decode temporal and combinatorial signaling inputs. While we showed that adding signaling information improved prediction of induced gene expression, this improvement varied across genes and we expect genes to differ in their regulation by STAT1, STAT3, and cooperating pathways. To interrogate where the model learns specific signaling-to-gene relationships, we systematically ablated individual signaling channels and retrained the model with the remaining signaling inputs. We first trained separate models lacking p-STAT1, p-STAT3, or p65/p-p38 signaling information. Because p65 and p-p38 signaling trajectories were similar across cytokine conditions (both driven by TNF), removing each individually had little effect on predictive performance, consistent with the model compensating using the remaining input. We therefore ablated p65 and p-p38 together, treating them as a single NF-***κ***B /MAPK input. For each ablated model, we then compared per-gene predictions with those of the full signaling-informed model to identify genes whose predictions depend selectively on specific signaling inputs.

For each gene, we calculated the Pearson correlation between measured and predicted fold changes across the seven held out cytokine conditions (**Fig. 4A**). We used these per-gene correlations to compare predictive performance across the signaling ablation models. Per-gene correlation distributions for both the p-STAT1 and p-STAT3 ablations shifted towards lower values relative to the full signaling-informed model, but remained higher than the sequence-only baseline, indicating that removing either feature reduced predictive performance. To identify genes most dependent on each signaling feature, we calculated the change in correlation between the full signaling-informed and ablated models (Δ***r*** = ***r_signaling_***_–***informed***_ − ***r_ablation_***) (**Fig. 4B**), where positive values indicate reduced performance after ablation. The Δ***r*** was positive for most genes in both ablations but varied widely, with some genes strongly affected and others unchanged, indicating that the predictive benefit of including each signaling input varied across genes. Similar analyses for unseen genes are shown in **Fig. S4A**.

**Figure 4:**
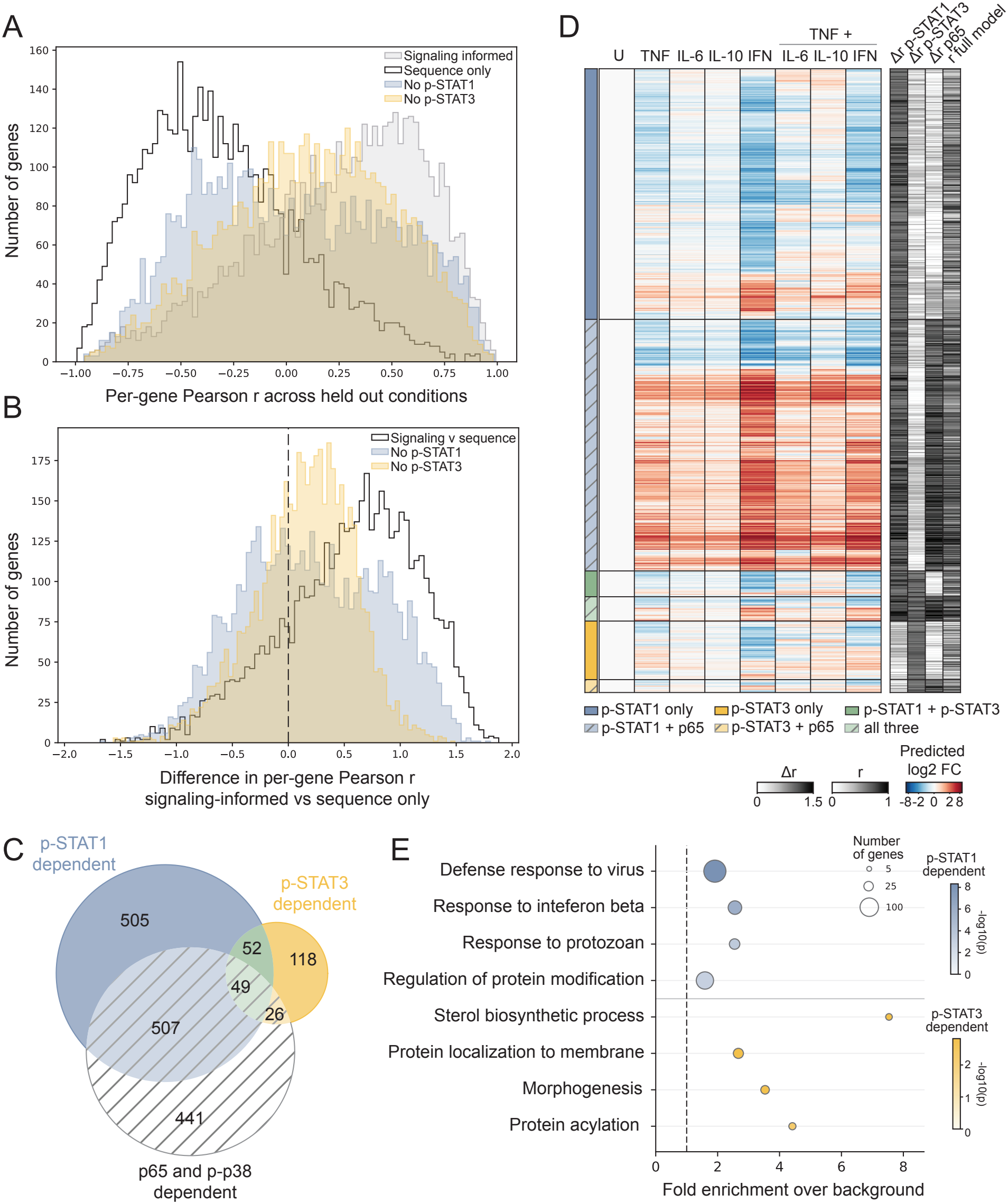
Signaling ablations identify gene-specific dependencies on signaling information. A. Distribution of per-gene Pearson r between the measured and predicted **ln *FC*** across the seven held out cytokine conditions, for DEGs whose sequences were seen during training. Predictions are shown for the signaling-informed model (grey), a sequence only version of the model (black outline), a model trained without p-STAT1 input (blue), and a model trained without p-STAT3 input (yellow). B. Distribution of the change in gene-wise performance (Δ***r*** = signaling-informed minus ablated model), from the models in A. Positive values indicate genes whose cross condition predictions improve when signaling information is included. C. Genes dependent on p-STAT1, p-STAT3, and p65/p-p38 signaling across both holdouts. A gene was classified as dependent on a signaling feature if it was at least directionally predicted by the signaling-informed model and its Δ***r*** decreased the most with the removal of that signaling input, detailed below. D. Genes predicted fold change across all stimulation conditions, where each condition was predicted based on a model trained on all other conditions. Genes are grouped by signaling feature dependency (i.e., p-STAT1 only, p-STAT3 only, etc). Rows are grouped by signaling dependency (left colored bar) and clustered within each group. Greyscale columns on the right show Δ***r*** for each ablation and r for the signaling-informed model. **E.** Gene Ontology biological process enrichment for p-STAT1 dependent (n=1012) and p-STAT3 dependent (n=144) genes regardless of p65/p-p38 dependence. Enrichment was tested with a one-sided Fisher’s exact test against all genes eligible for classification (n=4113). For each set, the most significant terms were grouped by overlap of their genes, and each row shows the most significant term of its group; (+n) indicates the number of additional terms in the group. p-STAT1 terms are shown above the grey line in blue and p-STAT3 terms below in yellow, ordered by p value. The x-axis shows fold enrichment, dot size indicates the number of genes, and color indicates -log10(p) on a separate scale for each set. The dashed line marks no enrichment.

To further characterize the gene specific signaling dependencies, we identified genes that were predicted by the signaling-informed model (r ≥ **0**) and whose correlation decreased beyond an estimated noise threshold after signaling feature ablation, defining distinct and overlapping groups of genes dependent on p-STAT1, p-STAT3, and p65/p-p38 signaling information (**Fig. 4C**). Prediction of 505 genes depended uniquely on p-STAT1 and 118 on p-STAT3, indicating that the two inputs inform partially distinct gene sets. We next examined the model predicted responses of each STAT-dependent group (**Fig. 4D**). Although the groups were defined only by changes in predictive performance, they showed distinct response profiles. For example, genes dependent on p-STAT1 showed a strong IFN response. We noted that IFN accounted for the largest predicted fold changes, consistent with the IFN containing conditions having the strongest measured responses. Within the p-STAT1-dependent group, genes that also depend on p65/p-p38 (hatched blue section) were strongly induced by IFN, while genes dependent on p-STAT1 alone (solid blue section) were more likely to be repressed by IFN. To test whether signaling dependent groups might also differ in their biological functions, we performed Gene Ontology enrichment^24,25^ analysis on the p-STAT1-dependent (n=1012) and p-STAT3-dependent (n=144) gene sets, using all genes eligible for assignment to a dependency group as the background (n=4113) (**Fig. 4E**). Consistent with known STAT1-dependent IFN induced cellular functions, genes dependent on the p-STAT1 input in our model were enriched for immune response processes, including defense to virus and response to IFN. p-STAT3-dependent genes also showed a distinct profile, with the strongest GO terms related to sterol biosynthesis. Together, these results indicate that the gene-specific dependencies identified through signaling ablation correspond to distinct transcriptional response programs and expected biological functions.

### Model-derived regulatory features correspond to experimentally observed STAT binding

Having established that signaling information improves prediction of cytokine-induced transcriptional responses in a gene-specific manner, we next asked what regulatory sequence features underlie these predictions. For each cytokine condition, we computed per-base attributions of the predicted fold change across the full 16,384 bp input window of every gene using the Input×Gradient^26,27^ method. We then called seqlets (4-50 bp regions with significantly positive or negative attribution) using a recursive seqlet algorithm.^28^ Seqlet counts rose with response magnitude, with the median per gene in each condition increasing from approximately 50 seqlets, among all DEGs, to approximately 300 for genes with |log fold change| > 5 (**Fig. 5A**). Because the model is conditioned on STAT signaling, we next used Find Individual Motif Occurrences^29^ (FIMO) to identify seqlets containing a STAT motif. These followed the same trend, with positive STAT seqlets increasing more than negative ones at higher fold changes (**Fig. 5B**). Thus, the model concentrates attribution in strongly responding genes, including at STAT-motif containing sequences.

**Figure 5:**
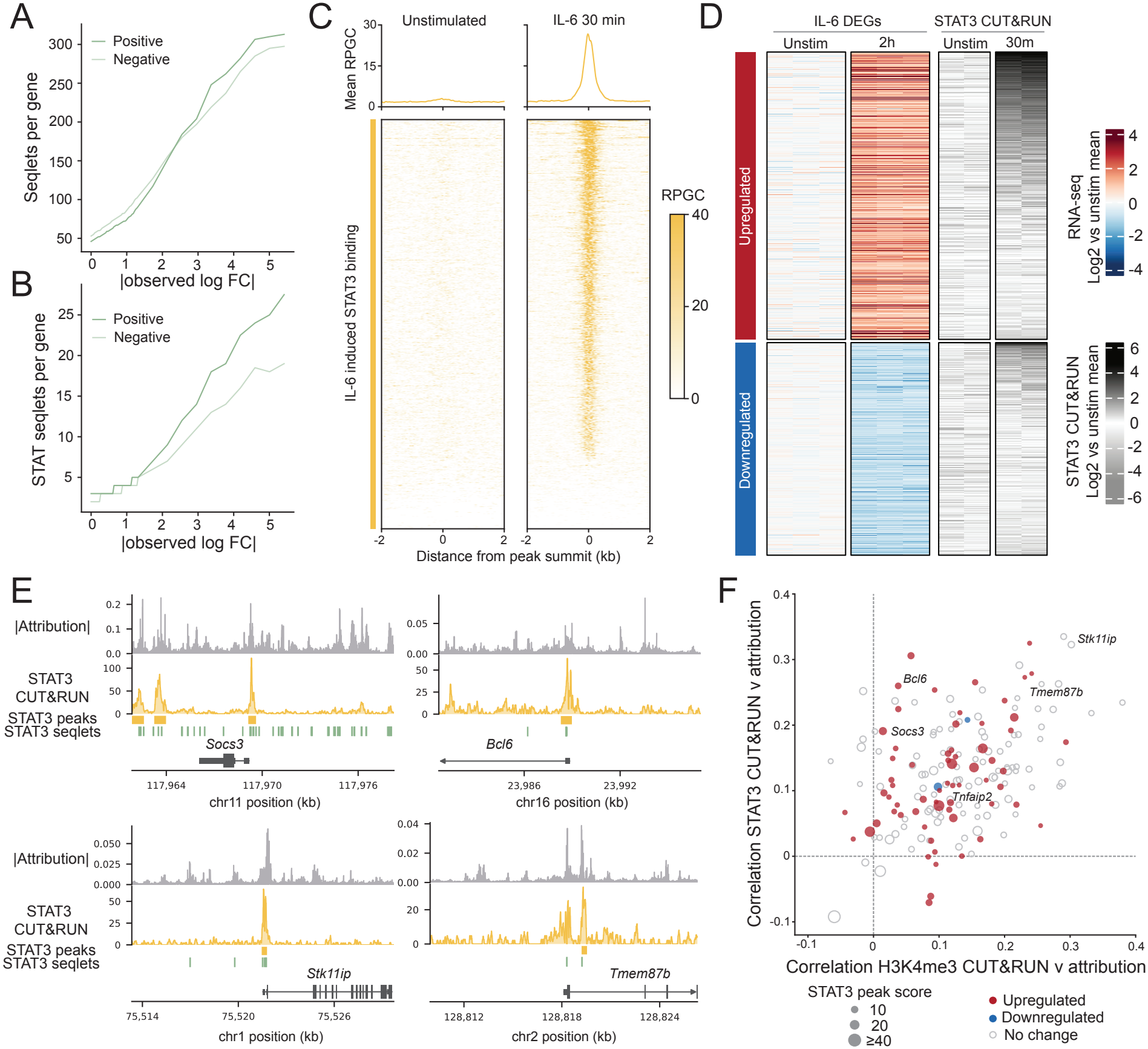
Model-derived regulatory features correspond to experimentally observed STAT binding. A. Median number of seqlets per gene with positive (dark green) or negative (light green) attribution. At each threshold on the x-axis, the median was calculated across gene-condition pairs with a measured absolute log fold change at or above that threshold. Seqlets were identified from the signaling-informed model’s sequence attributions for DEGs in each held out cytokine condition for both hold outs. Only thresholds with at least 50 gene-condition pairs are shown. B. Seqlets in A, restricted to show only seqlets containing a FIMO identified STAT family motif. C. STAT3 CUT&RUN binding signal in unstimulated and after 30 minutes stimulation with IL-6 (10ng/mL) in BMDMs, centered on the summits of IL-6 induced STAT3 peaks (±2kb, 20bp bins). IL-6 induced STAT3 peaks were called with MACS3 in each replicate and in neither unstimulated replicates. Top: RPGC-normalized mean signal across all peaks. Bottom: one row per peak, sorted by mean IL-6 signal across the window. D. (**Left**) Gene expression and STAT3 binding for IL-6 regulated genes. RNA-seq log2 expression in unstimulated cells and after 2h of IL-6 (10ng/mL) stimulation, relative to the mean of the unstimulated sample. (**Right**) STAT3 CUT&RUN signal in unstimulated cells and after 30 min of IL-6 stimulation, relative to the mean of the unstimulated samples. Signal is log2 (RPGC + 1) relative to the mean of the unstimulated replicates, measured in a 500 bp window centered on the summit of the strongest IL-6-induced STAT3 peak within 50kb of the TSS. Columns represent each replicate. E. Examples of absolute attribution from the signaling-informed model in the IL-6 condition (grey), IL-6 stimulated STAT3 CUT&RUN (yellow, RPGC, mean of two replicates), and STAT seqlets (green) for *Socs3*, *Bcl6*, *Stk11ip*, and *Tmem87b*. Attribution is shown per base across the model’s input window. F. Per-gene Pearson correlation between absolute attribution in the IL-6 condition and H3K4me3 CUT&RUN (x-axis) or STAT3 CUT&RUN (y-axis) across the 16,384 bp model input window, for DEGs with a reproducible STAT3 peak. Color indicates differential expression after IL-6 stimulation, and dot size indicates the score of the strongest STAT3 peak in the window.

Given that motif matches do not establish that STAT proteins bind these sites, we measured STAT3 binding directly by CUT&RUN in unstimulated BMDMs and after 30 minutes of IL-6 stimulation. IL-6 induced strong STAT3 binding at reproducible peaks, with little signal in unstimulated cells (**Fig. 5C**). IL-6 induced STAT3 binding was largely associated with upregulated genes (**Fig. 5D**), consistent with published STAT3 binding analysis in IL-10 stimulated macrophages.^30^ Because the model was trained without any STAT3 binding information, we next asked whether model attributions identify STAT3 bound regions. At IL-6 responsive genes (*Socs3*, *Bcl6*), as well as genes not differentially regulated by IL-6 at 2 hours (*Stk11ip*, *Tmem87b),* attribution in the IL-6 condition coincided with STAT3-bound regions and STAT motif-containing seqlets along the model input window (**Fig. 5E**). To quantify this, for each gene we calculated the Pearson correlation between the absolute attribution and the STAT3 or H3K4me3 CUT&RUN signal across the model input window (**Fig. 5F**). For most genes, attribution correlated positively with STAT3 binding and H3K4me3, a mark of active promoters. This is consistent with the model placing attribution at both promoters and STAT3-bound regions. Thus, without training on binding data, the model identifies regulatory features that correspond to experimentally observed STAT3 binding and contain STAT seqlets.

### Signal dependent STAT seqlets differ across cytokine and sequence contexts

The retrained ablation models shows highlighted signaling-to-gene dependencies, leading us to interrogate which regulatory sequence features mediate that dependence. We considered that independently trained models differ in more than the ablated input: attribution magnitudes vary in overall scale between models, and training runs differ by chance, so attribution changes between models reflect both the signaling ablation and model to model variability. Thus, to facilitate interpretation of signaling-dependent model attribution, we set one signaling input to zero at inference time while keeping the weights of the signaling-informed model fixed, which we refer to as a signaling input perturbation. Because all comparisons are made within the same model, differences in attribution can be attributed to the removed signaling input. We called a seqlet signaling-dependent if a seqlet from the signaling-informed model was “lost” (no seqlet overlapped the previously defined region) after signaling perturbation and lost specifically when one signal was perturbed but retained in other perturbation conditions. For example, perturbing p-STAT3 in the IL-6 condition has STAT seqlet-specific effects at the *Tnfaip2* gene (**Fig. 6A**); one high attribution region with STAT seqlets was retained after STAT3 perturbation, while attribution at another region was reduced so the seqlets were lost. For every cytokine condition, we quantified the fraction of seqlets lost specifically to each signaling perturbation (**Fig. 6B**, left). In each cytokine condition, the input whose perturbation affected the most seqlets matched the canonical pathway: p65/p-p38 in the TNF condition (40% lost), p-STAT3 in the IL-6 condition (29% lost), and p-STAT1 in the IFN condition (26% lost). STAT motif containing seqlets showed the same pattern (**Fig. 6B, right)**, indicating that STAT seqlets differ in which signaling input they depend on.

**Figure 6:**
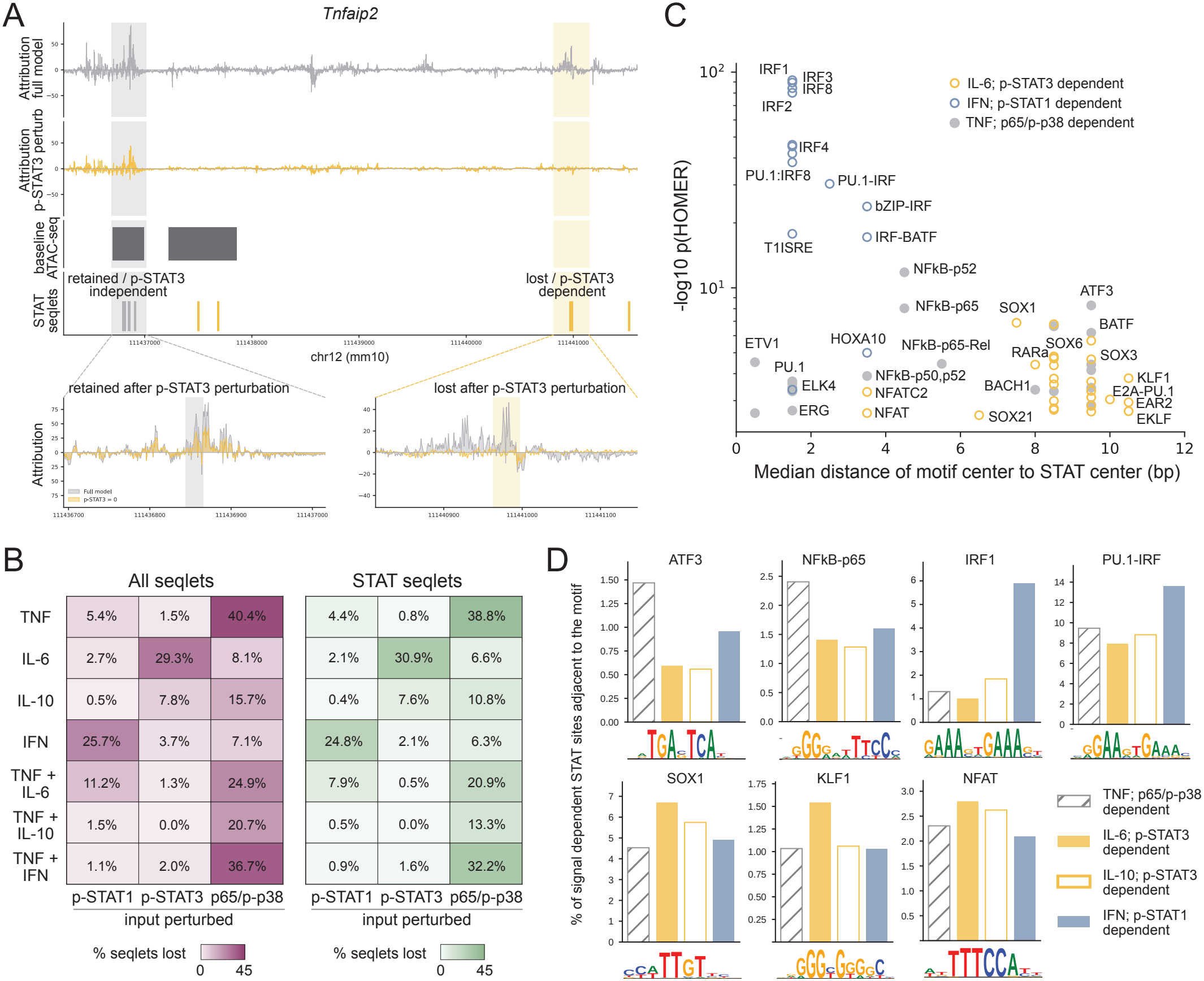
Signal dependent STAT seqlets differ across cytokine and sequence contexts. A. Attribution track calculated for the *Tnfaip2* gene in the IL-6 condition from the signaling-informed model (grey) and from the same model with the p-STAT3 input set to zero (yellow). Below are the baseline ATAC-seq^64^ peaks from unstimulated macrophages (grey boxes) and STAT seqlets (lines). Shaded regions mark a STAT seqlet retained (grey, p-STAT3 independent) and lost (yellow, p-STAT3 dependent) after p-STAT3 perturbation, zoomed in below with both attribution tracks overlaid. B. Percentage of seqlets lost when each signaling input was set to zero, for all seqlets (**left**) and STAT motif containing seqlets (**right**), in each held out cytokine condition. A seqlet was lost specific to one signal if no other seqlet overlapped it after signal perturbation, but it was retained when either of the other two signals was removed. Percentages are of all positive seqlets from the signaling informed model in that condition, for genes in both holdouts. C. Known motifs enriched within 20 bp of the STAT motif at signaling dependent STAT seqlets. Groups are STAT seqlets lost specifically to the canonical signal in each single cytokine condition, excluding seqlets shared between groups: IL-6 with p-STAT3 ablation, IFN with p-STAT1 ablation, TNF with p65/p-p38 ablation, and IL-10 with p-STAT3 ablation. Each group was compared against the other three groups using HOMER. Only motifs significantly enriched after Benjamini-Hochberg correction are shown; none were enriched among seqlets in the IL-10 group. The x-axis shows the median distance between the enriched motif center and the STAT motif center. The y-axis shows -log10(p) on a log scale. Colors indicate the group in which each motif was enriched. D. Percentage of signal-dependent STAT seqlets in each group from panel C with the indicated motif within 20 bp of the STAT motif center. Motifs were selected from those significantly enriched in panel C for p65/p-p38 dependent TNF seqlets (ATF3, NF-***κ***B p65), p-STAT1 dependent IFN seqlets (IRF1, PU.1-IRF) and p-STAT3 dependent IL-6 seqlets (SOX1, KLF1, NFAT). Motif logos are shown below each panel.

STAT motifs themselves did not differ between groups, suggesting that signaling dependence is not determined by the core STAT motif alone. We therefore asked whether sequence context distinguishes STAT seqlets by their signaling dependence. For each single cytokine condition, we selected the STAT seqlets lost specifically when the canonical signaling input was perturbed: p-STAT3 in IL-6 and IL-10, p-STAT1 in IFN, and p65/p-p38 in TNF. For each of these groups, we used HOMER^31^ to identify TF motifs significantly enriched within 20 bp of the STAT motif, comparing the STAT-adjacent sequences for each group with those of the other three groups (**Fig. 6C, 6D)**. For the IFN condition, p-STAT1-dependent STAT seqlets showed the strongest enrichment for IRF-family and ISRE motifs, which overlapped the STAT motif itself (median distance 1.5 bp), consistent with ISRE-type sites bound by STAT1- and IRF-containing complexes.^8^ In the case of TNF, perturbation of p65/p-p38 revealed signaling-sensitive STAT seqlets that were enriched for nearby NF-***κ***B motifs (median distance 4.5 bp), consistent with reports that STAT3 and NF-***κ***B engage overlapping or directly adjacent sequence at inflammatory gene promoters, where they may either compete for binding^32^ or cooperate to activate transcription depending on the flanking context.^33^ p65/p-p38-dependent seqlets were also enriched for AP-1 motifs located slightly farther away (median distance 9 bp), which may reflect MAPK-dependent regulatory mechanisms. Finally, in the IL-6 condition, p-STAT3 dependent STAT seqlets showed enrichment for several less-characterized candidate STAT-cooperating factors, including motifs for RARα, NFAT, SOX and KLF family motifs. No motif was significantly enriched among p-STAT3 dependent IL-10 seqlets. These results indicate that the signaling-informed S2F model links each signaling input to a distinct set of STAT seqlets, and that sequence features near the STAT motif reflect both known and putative signal-responsive regulatory elements.

## Discussion

Understanding the decoding of signaling-specific transcriptional responses requires connecting the signal received by the cell to the regulatory sequence of individual genes. Here we model cytokine-induced gene expression as a joint function of the signaling input trajectories and regulatory DNA. Explicitly incorporating signaling dynamics allowed the model to generalize to held-out cytokine conditions and do so even for genes that were not used in training.

Sequence-to-function models are increasingly extended to conditional input and current approaches include conditioning on gene expression, accessibility, and cell-state embeddings.^34–38^ These approaches are well suited for conditions that represent relatively stable cell states but become less relevant away from steady state. In a stimulated state, gene expression is itself an outcome of the regulatory process we are aiming to predict, making conditioning on gene expression potentially circular. Here we instead condition the modeling on signaling events that precede the transcriptional response using the dynamic abundance of different protein species during the first 90 minutes of signaling to predict gene expression measured at 2 hours. This places the conditioning in the causal path of extracellular stimulus and gene regulation. In our model, each stimulation condition is represented by its signaling trajectories, which allows prediction of held-out cytokine conditions directly from their signaling dynamics. Incorporating cytokine signaling time courses also allowed us to identify which regulatory sequences contributed to predicted changes in gene expression under different patterns of pathway activity.

While sequence models alone can identify candidate TF binding motifs,^15^ incorporating signaling dynamics allowed us to link individual STAT seqlets to the signaling inputs they depend on. By setting individual signaling inputs to zero at inference with the model weights fixed, we identified STAT seqlets that were lost specifically when one input was perturbed (e.g., phospho-STAT1 vs phospho-STAT3), and we refer to these as signaling-dependent seqlets. These seqlets differed in the motifs found within 20 bp of the STAT motif, and for IFN and TNF the enriched motifs matched known biology. In the type I interferon response, STAT1, STAT2, and IRF9 form a complex that binds interferon-stimulated response elements.^8^ Consistent with this, in the IFN condition, p-STAT1-dependent STAT seqlets were enriched for IRF and ISRE motifs that overlapped the STAT motif itself. In the TNF condition, p65/p-p38-dependent STAT seqlets were enriched for NF-***κ***B motifs a median of 4.5 bp away, in line with prior evidence that NF-***κ***B can cooperate with STATs by facilitating their recruitment to a subset of enhancers.^39^ That the model recovered both signal-specific contexts suggests it captures established cooperation between STATs and signal-responsive factors. The motifs enriched at p-STAT3-dependent STAT seqlets in the IL-6 condition (RARα, NFAT, SOX, and KLF families) point to less well-characterized candidate mechanisms, though literature evidence does support a role for some of these regulators in STAT3-driven gene expression.^40,41^ Motif spacing may help guide hypotheses regarding mechanisms of TF interactions, as closely spaced motifs could support local cooperation while more distant motifs could contribute to the same transcriptional response through separate regulatory elements. Measuring transcription factor occupancy after cytokine stimulation would help determine whether candidate factors bind in the same regulatory regions as STAT3, and profiling chromatin accessibility before and after stimulation would help determine whether changes in STAT3 binding coincide with changes in accessibility.

Prior studies in macrophages have leveraged live-cell imaging of NF-***κ***B translocation to link features of signaling dynamics to stimulus identity and to distinct patterns of gene expression,^42,43^ motivating systematic efforts to understand why individual genes differ in their sensitivity to a given signal. Models that use gene-specific kinetic parameters have explained how genes may respond differently to TF dynamics,^11,44^ and our approach makes regulatory DNA sequence an explicit model input to link sequence features with gene-specific sensitivity to signaling. Mechanistic models of signaling offer a complementary opportunity to quantitatively assess how alterations in upstream regulators shape TF dynamics and, in previous work, we coupled a mechanistic model of JAK-STAT signaling to a machine learning model to predict the effects of kinase inhibition on both STAT activity and cytokine-induced gene expression.^17^ Integrating such models with the signaling-informed S2F model described here could extend this approach to regulatory DNA. STAT activation profiles simulated under perturbations, such as kinase inhibition, could serve as inputs to predict which genes are sensitive to altered signaling and which sequence features may account for that sensitivity, generating testable hypotheses about the regulatory sequences involved.

The ability of TF dynamics to encode stimulus identity raises the question of how much information is needed to predict cytokine-induced gene expression. Binary indicators could specify which pathways are active, and summary statistics, such as area under the curve for each signaling marker could capture cumulative activity. We used continuous signaling trajectories to retain changes in signal magnitude, duration, and timing that mechanistic models can predict following an upstream perturbation. This representation allows us to ask whether quantitative features, such as differences in STAT amplitude and duration observed across our tested cytokine conditions, are predicted to elicit distinct gene programs even when their cumulative activity is similar. Quantitative signaling inputs may be particularly useful when the same pathway is activated with different magnitudes or dynamics, as occurs across stimuli, perturbations, and disease states. Because signaling is represented directly rather than through a categorical condition label, the same framework can accommodate continuously varying biochemical inputs.

Extending this approach across cell states or cell types introduces another source of regulatory variation, because the same signaling input may produce different transcriptional responses when different regulatory elements are accessible. Incorporating chromatin accessibility alongside signaling and sequence could therefore help distinguish variation in the upstream signal from variation in the regulatory landscape through which that signal acts. Time raises a related issue. Here, we focus on an early transcriptional response, with signaling measured over the first 90 minutes and gene expression at two hours, an interval over which the pre-existing regulatory landscape is likely to remain a useful approximation, allowing the response to be modeled primarily as a function of regulatory sequence and changing signaling activity. At later times, stimulus-induced changes in chromatin accessibility may themselves become important determinants of gene expression, so modeling longer-term responses may require conditioning on changes in the regulatory landscape as well as on the evolving signaling state.

This work establishes a proof of concept for modeling gene expression as a joint function of signaling dynamics and regulatory DNA, laying the groundwork for targeting the gene programs that underlie distinct cellular functions and disease states.

### Data and code availability

- Bulk RNA-seq and CUT&RUN data generated and used in this study have been deposited to GEO and are publicly available at GSE359039 and GSE359040.

- Code for this model and analysis has been uploaded with documentation on Github and is publicly available (https://github.com/gottschalklab/signaling_s2f).

- Model weights are available on Zenodo (DOI: <u>10.5281/zenodo.25078301</u>).

## Acknowledgements

We thank the members of the Gottschalk, Chikina, and Faeder labs and our colleagues at the Center for Systems Immunology for helpful discussions and feedback. We thank the Health Sciences Sequencing Core at UPMC Children’s Hospital of Pittsburgh for library generation and sequencing and the Division of Laboratory Animal Resources. We also thank the Center for Research Computing for providing computing resources (this work used the HTC cluster supported by the NIH award S10OD028483).

This work uses the Delta system at the National Center for Supercomputing Applications (NCSA) through ACCESS allocation NAT260005. The Advanced Cyberinfrastructure Coordination Ecosystem: Services & Support (ACCESS) program is supported by U.S. National Science Foundation grants #2138259, #2138286, #2138307, #2137603, and #2138296.

This work was supported by the National Institute of General Medical Sciences grant 1R35GM146896, R.A.G. A.R.M was supported by a National Institute of Allergy and Infectious Disease fellowship F31AI201782. J.R.F was supported by R21AI199943. M.C. was supported by R01HG013724 and DBI-2238125.

## Author Contributions

Scientific motivation, A.R.M., J.R.F., R.A.G.; approach design, A.R.M., A.T.B., M.C., R.A.G.; interpretation, A.R.M., R.A.G.; computational implementation, A.R.M., A.T.B.; formal analysis and visualization, A.R.M., Y.Y., R.A.G.; data curation, Y.Y., A.R.M., C.I.L.; experimental data generation, Y.Y.; writing, A.R.M., R.A.G.; reviewing and editing, A.R.M., C.I.L., J.R.F., M.C., R.A.G.; supervision, J.R.F., M.C., R.A.G.

## Methods

### Experiments and quantification

#### Mice and bone marrow derived macrophage (BMDM) differentiation

Female C57BL6/J mice (from 8-12 weeks old) were purchased from Jackson Laboratory and maintained in pathogen-free environments. All procedures were approved by the Institutional Animal Care Committee of the University of Pittsburgh (IACUC). Mice were euthanized and bone marrow cells were isolated from the femurs and tibias. The bone marrow cells were cultured and differentiated in Dulbecco’s modified Eagle’s medium (DMEM) with 10% fetal bovine serum (FBS), penicillin/streptomycin (100U/ml), 2mM L-glutamine, and 20mM Hepes with recombinant mouse M-CSF (60ng/ml; R&D Systems) for 6 days in the 37°C incubator at 5% CO2.

#### Cytokine stimulation

On day 6 of BMDM culture, cells were scraped with cell lifter using cold 1X PBS and replated in either 96-well (30,000 cells per well, 100uL each well) or 48-well plates (300,000 cells per well, 200uL each well) for IF and RNA-seq plates respectively and rested overnight in the 37°C incubator at 5% CO2. For the IF experiment, cells were stimulated on day 7 with IL-6 (R&D Systems, 10ng/mL), IL-10 (R&D Systems, 10ng/mL), IFN (R&D Systems, 10ng/mL), TNF (R&D Systems, 10ng/mL), TNF+IL-6, TNF+IL-10, and TNF+IFN respectively at indicated time points.

#### Immunofluorescence imaging and analysis

After stimulation is done, cells were fixed for 15 minutes with 4% paraformaldehyde (PFA) at room temperature and permeabilized with 100% methanol for an additional 10 minutes at 4°C. Cells were then blocked in PBS with 5% goat serum and 0.3% Triton X-100 for one hour at room temperature. After blocking, cells were stained with primary antibodies diluted in PBS with 1% bovine serum albumin (BSA) and 0.3% Triton X-100 at 4°C overnight. The following primary antibodies were used: anti-pSTAT1 Y701 (Cell Signaling Technology 9167, 1:200), anti-pSTAT3 Y705 (Cell Signaling Technology 4113, 1:200), anti-NF-***κ***B p65 (Cell Signaling Technology 8242, 1:400), anti-p-p38 MAPK T180/Y182 (Cell Signaling Technology 9216, 1:400). Cells were then washed and stained for 2 hours at 4°C in the dark with the following secondary antibodies: goat anti-rabbit AlexFluor 488 (Invitrogen A11008, 1:500), and goat anti-mouse AlexFluor 647 (Invitrogen A21235, 1:500). Cells were lastly stained with Hoechst 3342 (Thermo Fisher Scientific). The cells were imaged and analyzed with the CellInsight CX5 High Content Screening Platform and HCS Studio (Thermo Fisher Scientific).

Nuclear mean fluorescence intensity (MFI) values were measured for p-STAT1, p-STAT3, p65 translocation (NF-***κ***B), and p-p38 (MAPK) across seven cytokine stimulation conditions (TNF, IL-6, IL-10, IFN, TNF+IL-6, TNF+IL-10, and TNF+IFN) at nine timepoints between 0-90 minutes, across two independent experiments with two biological replicates. For each experiment, signaling marker, and replicate, each cell’s MFI value was divided by the highest mean MFI observed across all stimulus combinations and timepoints, placing values on an approximate 0-1 scale. One timepoint was removed prior to analysis (IL-6 stimulation at 20 min for p-STAT1 and p-STAT3 in experiment 2 replicate 2). Cells below the 5^th^ or above the 95^th^ percentile of normalized MFI values were removed. The remaining distributions are shown in **Figure 1B** and used for trajectory simulation.

#### RNA-seq analysis

Cells in the 48-well plate were lysed with TRIzol Reagent (Ambion) and RNA was isolated with the Direct-zol RNA MicroPrep Kit (Zymo Research). Libraries were generated with the Illumina Stranded mRNA Library Prep kit (Illumina: 20040534). 100 ng of input RNA was used for each sample. Sequencing was performed on Illumina NextSeq 2000, using a P4 100 flow cell. The pooled library was loaded at 750 pM and sequencing was carried out with read lengths of paired-ends at 2x58 bp, with a target of 30 million reads per sample. Sequencing data was demultiplexed by the on-board Illumina DRAGEN FASTQ Generation software (v3.10.12). BMDMs were stimulated with 10 ng/ml of TNF, IL-6, IL-10, IFN, TNF+IL-6, TNF+IL-10, and TNF+IFN and measured at 2 hours. Paired-end RNA sequencing reads were processed by trimming adapter and low-quality sequence trimming with Trim Galore.^45^ Reads were aligned to the UCSC Genome Browser^46^ Mus musculus reference genome (mm10) using STAR^47^ with GENCODE^48^ vM10 gene annotation and ENCODE-standard alignment parameters.^49,50^ Read counts were obtained for each gene using featureCounts.^51^

Differential gene expression analysis was performed using DESeq2^52^ comparing each cytokine stimulation condition to the unstimulated control, after filtering out genes with a mean raw count of 10 or less across all samples. Genes were considered differentially expressed if they had an adjusted p-value < 0.05 (Benjamini-Hochberg) and an absolute fold change > 1.5 after apeglm^53^ shrinkage. This analysis identified 7,182 differentially expressed genes (DEGs) across the seven stimulation conditions. Of these, 6,510 are in the gene set used for model training (see ***Training*** section) and are shown in **Figure 1C** as log2 fold change relative to the mean of the unstimulated replicates, clustered hierarchically (correlation distance metric, complete linkage). Because log2 fold changes span a wide range, from lower responses to IL-6 and IL-10 to stronger responses to TNF and IFN, colors use a symmetric inverse hyperbolic sine (asinh) scale, approximately linear for |log2 fold change| < 0.5 and compressed beyond, saturating at the 99.99^th^ percentile of the |log2 fold change|.

#### STAT3 CUT&RUN

The CUT&RUN protocol was performed following a previously described protocol.^54^ On day 6 of BMDM culture, cells were scraped with cell lifter using cold 1X PBS and replated in 6-well plate. On day 7, the cells were either stimulated with 30 minutes of IL-6 (R&D Systems, 10ng/mL) or without stimulation. 500,000 to 800,000 BMDMs were collected in each condition and washed with 1X PBS two times in low-protein bind tubes. Cells were lightly fixed using 0.1%PFA for 10mins and quenched with 250mM glycine for 5 minutes at room temperature. Cells were then washed two times with PBS and transferred to V-plate to centrifuge at 2000rpm for 4 minutes and incubated in antibody buffer (1× eBioscience permeabilization buffer, 1× cOmplete EDTA-free protease inhibitor cocktail (Roche), 0.5 mM spermidine and 2 mM EDTA in nuclease-free water). Anti-STAT3 antibody (Cell Signaling Technology, clone 124H6, catalog no.9139) was added at [1:50], and samples were incubated overnight at 4 °C. Rabbit IgG (EpiCypher, SKU: 13-0042) served as a negative control and H3K4me3 (EpiCypher, SKU: 13-0060) as positive control. Cells were then washed with buffer 1 (1× eBioscience permeabilization buffer, 1× cOmplete protease inhibitor (Roche) and 0.5mM spermidine in nuclease-free water) two times and were resuspended in 50 µL of buffer 1 containing 1× pAG-MNase (Cell Signaling Technology, catalog no. 57813) and incubated for 1h at 4°C. After incubation, cells were washed in buffer 2 (25mg 0.05% (w/v) molecular grade Saponin (Sigma) in 50mL final volume, 1× cOmplete EDTA-free Protease Inhibitor (Roche), 0.5 mM spermidine in 1× PBS) for three times. To activate targeted digestion, cells were resuspended in calcium buffer (buffer 2 supplemented with 2 mM CaCl₂) and incubated for 30 min at 4°C. Digestion was quenched by adding 2× stop buffer (buffer 2 supplemented with 20mM EDTA and 4mM EGTA) containing 1pg of *Saccharomyces cerevisiae* spike-in DNA (Cell Signaling Technology, catalog no. 29987). Samples were incubated for 15 min at 37 °C. Subsequently, the reverse cross-linkingsteps were done using 10µL of 1% SDS (Promega Molecular grade V6551, 0.1% final) and 1.5µL of proteinase K (Thermo Scientific 25530049, 20 mg/mL) were added to each reaction, and the samples were incubated overnight at 56°C in a thermomixer. Sample DNA purification was performed with a MinElute PCR Purification Kit (Qiagen, catalog no. 28004) with an elution volume of 20µL in elution buffer. Sequencing libraries were prepared with the CUTANA CUT&RUN Library Prep Kit (EpiCypher, catalog no. 14-1001).

#### CUT&RUN data processing and analysis

Paired-end reads were trimmed and the resulting reads shorter than 20 nucleotides were excluded using cutadapt (v5.1). Trimmed reads were then aligned to the mouse genome (mm10/GRCm38) with Bowtie2 (v2.5.4). Duplicate fragments (Picard MarkDuplicates v3.4.0) and fragments in mm10 blacklisted regions (BEDTools v2.31.1) were removed. *S. cerevisiae* spike-in DNA was used for quality control only, and signal was normalized to 1× genome coverage (RPGC), with 10bp bins, 30bp smoothing and read centering. Peaks in each condition were called with MACS3 (v3.0.4). For reproducible STAT3 binding across conditions, peaks from the two IL-6-stimulated replicates were merged, and only intervals that had peaks from both replicates were used. Each consensus peak had its summit and score from the replicate peak with the highest fold enrichment. Consensus peaks present in either unstimulated replicate were removed. For signal heatmaps, deepTools (v3.5.6) computeMatrix was used to compute the average RPGC signals in 20bp bins across ±2kb around each peak summit, then the signals were averaged across biological replicates within each condition. For genome browser views, replicate bigWigs were averaged using deepTools bigwigAverage (10bp bins) and plotted with pyGenomeTracks (v3.9) against Ensembl protein-coding gene models.

### Machine learning prediction and validation

#### Simulating signaling trajectories

For each signaling marker and cytokine stimulus, the trimmed distributions (see ***Immunofluorescence imaging and analysis***) were pooled across both experiments and replicates. The mode of the distributions at each measured timepoint was estimated as the highest peak of a Gaussian kernel density estimate (KDE). We use the mode because for bimodal distributions, where a non-responding subpopulation is present, it selects the dominant responding population. For each signaling marker in each cytokine stimulus, a gamma pulse function with a sustained background

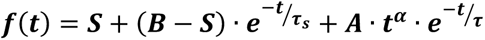

was fit to the modes. The baseline, B, and the sustained level, S, were fixed to the modes at 0 and 90 min, anchoring each curve to the observed pre-stimulation level and to the late intensity it settles towards, so that only the shape of the transient response was fit. The fitted curve has two components: a background that shifts from B to S with timescale ***τ_s_***, and a transient pulse with amplitude A, rise steepness, ***α***, and timescale, ***τ***, which peaks at ***t*** = ***α*** · ***τ***. These four parameters were fit by bounded nonlinear least squares across all nine timepoints, with ***α*** ≥ **2** to ensure a sigmoidal rise (all bounds are given in the code). Cell-to-cell variability was introduced by multiplying the fitted curve by a scaling factor drawn from a log-normal distribution with mean 1 and coefficient of variation equal to that of the observed cells at the measured timepoint nearest the fitted peak. Scale factors were sampled independently for each signaling marker, and values were clipped at zero. 1,000 trajectories were simulated for each signaling readout in each cytokine condition at one minute resolution for 0-90 min. All simulated trajectories were used as model inputs. Figure 1B shows 300 randomly sampled trajectories per condition, restricted to those with peak MFI between the 5^th^ and 95^th^ percentiles.

#### Signaling-informed S2F model architecture

The signaling-informed S2F model predicts each gene’s unstimulated expression from DNA sequence, and its cytokine-induced fold change from DNA sequence combined with the corresponding signaling trajectories (**Fig. 2A**). The model consists of a sequence encoder, a signaling encoder, a feature-wise linear modulation (FiLM^23^) layer that combines the two embeddings, and two output heads.

The sequence encoder generates one embedding for each gene from a 16,384 bp window centered on its transcription start site (TSS), defined as the 5’ end of the gene in the GENCODE^48^ vM10 annotation. Each gene’s sequence was extracted from the mm10 genome and one-hot encoded. Genes on the minus strand were reverse complemented so that all sequences are in the sense orientation. Sequences were encoded with the embedding tower of the pretrained Borzoi^13^ model (replicate 0 of the published models) through the gReLU^55^ package. The tower’s output was averaged across sequence positions to give a 1,920 dimensional sequence embedding per gene. Borzoi was finetuned with low-rank adaptation (LoRA^22^) applied to the query, key, value, and output projections of its attention layers (rank=8, scaling factor ***α***=16, dropout=0.05), with all other Borzoi weights kept frozen.

The signaling encoder generated one signaling embedding per cytokine condition. Each stimulation condition is represented by 1,000 simulated signaling trajectories (see ***Simulating signaling trajectories***), each with four channels (p-STAT1, p-STAT3, nuclear p65, and p-p38) over 91 timepoints (0-90 min). Each trajectory was passed through three one-dimensional convolutional layers along the time axis, with the four signaling markers as input channels (kernel size=7, 256 channels, GELU activation after each layer), and averaged over time, producing a 256 dimensional embedding per trajectory. Signaling trajectory embeddings were combined by attention pooling^56^: a two layer network (linear, tanh, linear) assigned each trajectory a score, the scores were normalized with a softmax across the condition’s trajectories, and the weighted sum of each condition’s trajectory embeddings produced one 256 dimension signaling embedding per cytokine condition, jointly encoding information from all four markers.

The signaling embedding modulates the sequence embedding through FiLM. Two linear layers map the signaling embedding to a scale vector, ***γ***, and a shift vector, ***β***, each 1,920 dimensions, and the modulated embedding is produced by ***γ*** ⊙ ***s*** + ***β***, where s is the sequence embedding and ⊙ denotes elementwise multiplication. Because ***γ*** and ***β*** depend only on the condition, each cytokine condition applied its own scaling and shift to the sequence features of every gene. The same sequence embedding is therefore transformed directly under each condition, allowing the predicted response of a gene to depend on both its sequence and the signaling input.

Two output heads with the same structure (a linear layer from 1,920 to 960 dimensions, GELU, and a linear layer to a single output) produce the predictions. The baseline head takes the unmodulated sequence embedding and predicts the log expression of the gene in unstimulated cells. The fold change head takes the FiLM modulated embedding and predicts the log fold change in expression between the stimulated condition and the unstimulated control. The likelihoods used to train each head are described in ***Model training***.

To compare against a baseline without signaling information, a sequence only version of the model was built with the same architecture, except that the fold-change head takes the unmodulated sequence embedding (the signaling encoder and FiLM layer are not used).

#### Training data

Model inputs and training targets were built from the processed RNA-seq count matrix and simulated signaling trajectories described above. Genes were restricted to protein-coding, immunoglobulin, T-cell receptor, and pseudogene biotypes (GENCODE^48^ vM10). Genes with a mean raw count less than 10, across replicates, in every condition, were removed to exclude genes that were effectively not expressed. The remaining 11,927 genes (99.7% protein-coding) were used for training and evaluation, while downstream analysis focused on the differentially expressed genes (see **RNA-seq analysis**).

Gene replicate counts were summed within each condition, giving one count per gene per condition. Size factors were estimated for each sample with the DESeq2^52^ median-of-ratios method, and each condition’s size factor was the sum of the replicates’ size factors, matching the summed counts. Each training example paired one gene with one condition and consisted of the gene’s sequence, its count in that condition, its count in the unstimulated control, and the simulated signaling trajectories for that condition. The unstimulated control was assigned an all-zero signaling input. No data augmentation (reverse complement or sequence shift) was used.

Genes were assigned to the eight genomic folds defined by the Borzoi^13^ mouse sequence regions. Fold 7 was held out as the test set (1,398 genes) and fold 6 as the validation set (1,506 genes). The remaining 9,023 genes in folds 0-5 were used for training. No test gene input window overlaps a training gene input window. These folds differ from the ones held out during Borzoi pretraining (folds 3 and 4). Performance on held out genes therefore measures generalization to genes not seen by the finetuned and signaling conditioned components of the model. All reported predictions are for a cytokine condition withheld during training (see **Leave-one-condition-out (LOCO) training strategy**), so even genes seen in training are evaluated on a condition the model has never seen.

#### Leave-one-condition-out (LOCO) training strategy

To test whether the model generalizes to cytokine conditions it has not seen, we use a leave-one-condition-out (LOCO) training strategy. For each of the seven stimulation conditions, a separate model was trained with that condition removed from all genes in the training, validation, and test sets, giving seven LOCO models. After training, each model predicted the held out condition for all genes, using that condition’s simulated signaling trajectories as input. All reported predictions for a condition come from the LOCO model that withheld it. This design allows evaluation along two axes. Seen genes (training genes evaluated on the held out condition) test generalization to a new condition for genes whose sequences, and whose response to the other six conditions, were seen during training. Unseen genes (test genes evaluated on the held out condition) test generalization to both a new condition and new genes.

Performance was measured as the per-gene Pearson correlation between measured and predicted natural-log fold change (**ln *FC***) across the seven conditions. Measured **ln *FC*** were computed as the log ratio of stimulated to control counts summed across replicates, corrected for differences in condition size factors (the sum of the replicate size factors). Gene-condition pairs with a zero count in either the stimulated or control condition were excluded, and genes with fewer than three remaining conditions were not scored. Predicted **ln *FC*** were the output of the fold change head. Performance was also summarized per condition as the Pearson correlation between measured and predicted **ln *FC*** across genes. Unless stated otherwise, all metrics were restricted to DEGs for seen and unseen genes, in both cases evaluated on the held out condition.

#### Model training and optimization

The model was trained by minimizing a weighted sum of the two head losses, ***L*** = ***w*** · ***L*_1_** + ***L*_2_**. The baseline loss, ***L*_1_**, is the Poisson negative log-likelihood of the unstimulated control count, with the control’s log size factor as an offset. The fold change loss, ***L*_2_**, is the binomial negative log-likelihood of the stimulated count relative to the control count. Its success probability is determined by the predicted log fold change plus the difference between the condition and control log size factors. The baseline loss, ***L*_1_**, was computed for all training examples and the fold change loss, ***L*_2_**, for stimulated examples only. The baseline weight was set to ***w*** = **10**^−**8**^ so that finetuning of the shared sequence encoder was driven by fold change prediction, the primary task of the model.

Parameters were optimized with AdamW^57^ (weight decay **3** × **10**^−**4**^ ) and a batch size of 28. The learning rate was **10**^−**4**^ for the signaling encoder, FiLM^23^ layer and output heads, and **10**^−**5**^ for the Borzoi^13^ LoRA^22^ parameters. Gradients were clipped to a maximum norm of 0.5. The learning rate was halved whenever the validation metric failed to improve for more than eight consecutive epochs. The validation metric was the Pearson correlation between the measured and predicted **log**(**1** + ***count***) for stimulated conditions across validation genes, where the predicted count is the product of the predicted baseline and fold change. It was computed only on conditions included in training, so the held out condition was never used for model selection. The checkpoint with the highest validation metric was retained. Training stopped when the metric had not improved by more than 0.001 for 20 epochs, with a minimum of 8 and a maximum of 50 epochs.

Models were implemented in PyTorch^58^ and PyTorch Lightning, with LoRA from PEFT and pretrained Borzoi weights loaded through gReLU.^55^ Each model was trained on a single NVIDIA GPU (L40, A100, RTX A4500 or RTX A4000, depending on cluster availability) with random seed 19.

#### Model ablation experiments

To determine how much the signaling input contributes to the model’s predictions, we performed three types of ablation. The first two retrain the model without some or all of the signaling input. The third removes signaling input from the trained signaling-informed model at prediction time.

To measure the contribution of signaling as a whole, we trained a sequence-only model in which the fold change head receives the Borzoi sequence embedding directly, without the signaling encoder or FiLM layer. All other components, the training procedure and the LOCO strategy were identical to those of the signaling-informed model, giving seven sequence-only models (**Fig. 3B,C**).

To measure the contribution of individual signaling markers, we retrained the model with p-STAT1 or p-STAT3 removed from the signaling input. Signals for nuclear p65 and p-p38 were removed together because both are induced by TNF and their trajectories are similar across conditions. In each model with a marker left out of training, the signaling encoder was built with fewer input channels and receives only the remaining markers’ trajectories. Each variant was trained with the same procedure and LOCO strategy as the full model, giving seven models per variant (**Fig. 4A,B**).

To test how the trained signaling-informed model uses each marker without retraining, we set marker trajectories to zero at inference time (**Fig. 6**). For each full LOCO model, the held out condition’s trajectories for p-STAT1, p-STAT3, or p65 and p-p38 together were set to zero, and predictions were recomputed. Model weights were unchanged. Attribution scores under these ablations are described below.

#### Calculating model attribution scores

To identify the sequence features that drive each prediction, we computed nucleotide-resolution attribution scores with Input×Gradient,^26,27^ implemented in Captum.^59^ Attributions were computed for the output of the fold change head, the predicted **ln *FC***, with respect to the one-hot encoded input sequence of each gene. For each signaling-informed LOCO model, the fold change head was conditioned on the held out condition’s signaling trajectories, so the attributions for each condition came from the model that never saw that condition during training. Attributions were computed for seen and unseen DEGs across the full 16,384 bp input window (**Fig. 5E**). Because the input is one-hot encoded, the product of gradient and input is nonzero only at the observed base, and summing over the four nucleotide channels gives a single score per position. Positive scores mark bases that increase the predicted fold change, and negative scores mark bases that decrease it. For the inference-time ablations, attributions were recomputed in the same way with the target marker trajectories of the held out condition set to zero (**Fig. 6A**) (see ***Model ablation experiments***).

#### Seqlet calling and STAT motif annotation

Seqlets, short contiguous regions of high attribution, were identified from the per-position attribution scores with the recursive seqlet calling algorithm in tangermeme^28^ (v1.0.3). Seqlets were called separately for each LOCO model and gene set (seen or unseen genes), on the attributions for that model’s held out condition. Seqlets of 4-50 bp were called at ***p*** < **0.005**, relative to the attribution scores of all genes in that set. Five additional flanking bases were added to each side of every seqlet. Positive seqlets were called on the attribution scores and negative seqlets on the sign-inverted scores.

Seqlets were annotated as STAT motifs by scanning their sequence with FIMO^29^ (MEME suite v5.5.9) on both strands, using the six STAT position weight matrix (STAT1-4 and STAT6) in the HOCOMOCO v12 core collection.^60^ For each seqlet, the best hit (lowest p-value) was retained, and a seqlet was classified as a STAT seqlet if this hit had ***p*** < **10**^−**3**^.

To test whether genes with stronger responses carry more high attribution sequence, we counted positive and negative seqlets, and STAT seqlets of each sign, for every gene-condition pair, using each condition’s held out LOCO model. Seen and unseen DEGs were pooled across all seven conditions. For this analysis the fold change was computed as the log ratio of stimulated to control summed counts with a pseudocount of 1, without size factor correction. For thresholds on the absolute log fold change, spanning 0 to the maximum (40 evenly spaced thresholds up to the 90^th^ percentile and 20 above it), we computed the median number of seqlets per gene-condition pair among pairs at or above the threshold. The sweep was stopped once fewer than 50 pairs remained (**Fig. 5A,B**).

#### Comparison of attributions with CUT&RUN

Attributions were compared with STAT3 CUT&RUN from IL-6 stimulated cells and H3K4me3 CUT&RUN from unstimulated cells, using the IL-6 condition of the signaling-informed LOCO model where IL-6 was held out. For each seen and unseen DEG, we computed the Pearson correlation between the absolute attribution score and the CUT&RUN at each base across the 16,384 bp input window. CUT&RUN tracks were oriented in the gene’s sense direction to match the model input. The STAT3 CUT&RUN signal was the per-base mean of the two IL-6 replicates. Genes with no CUT&RUN signal in the window were excluded. For the gene level comparison (**Fig. 5F**), we selected the 172 genes whose input window overlapped a reproducible STAT3 IL-6 consensus peak. These genes were annotated by IL-6 differential expression and by the score of the strongest overlapping peak.

For selected genes (**Fig. 5E**), attribution scores, STAT3 CUT&RUN tracks, and STAT seqlets (positive and negative) were plotted together across the model’s 16,384 bp input window, with the gene structure taken from the principal GENCODE vM10 transcript.

#### Signaling-dependent gene groups and enrichment

To identify which signaling markers each gene’s prediction depends on, we compared per-gene correlations (see **LOCO training strategy**) between the signaling-informed model and each model trained without one signaling marker. For each removed marker (p-STAT1, p-STAT3, or p65 and p-p38), we measured how much the gene’s correlation dropped when that marker was removed. This was done for both seen and unseen DEGs. A gene was considered dependent on a marker if the signaling-informed model predicted its fold changes at least in the right direction (a non-negative correlation) and removing the marker lowered the correlation by more than expected from noise (**Fig. 4C**).

To set this noise threshold, we used the cases where removing the signaling information made a gene’s prediction better. Removing information should not improve a prediction, so these improvements reflect variability between independently trained models. The threshold was set to the 90^th^ percentile of these improvements, pooled across the sequence-only model and the three models trained without one marker, across seen and unseen genes. This gave a threshold of 0.81 for the drop in correlation. Seen and unseen genes were then pooled to form the dependency groups. Genes dependent on p-STAT1 but not p-STAT3 formed the p-STAT1-dependent set (1,012 genes), and genes dependent on p-STAT3 but not p-STAT1 formed the p-STAT3-dependent set (144 genes), regardless of whether they also depended on p65 and p-p38. There were 101 genes that depended on both STATs.

We tested whether biological pathways were over-represented in the p-STAT1- and p-STAT3-dependent sets using a one-sided Fisher’s exact test against the mouse GO biological process^24,25^ gene sets from MSigDB.^61,62^ The background was every gene that could have been assigned to a set: DEGs present in all models that the signaling-informed model predicted at least in the right direction (4,113 genes). Outdated gene symbols were updated with Mygene.info^63^ before matching. p-values were corrected for multiple testing with the Benjamini-Hochberg method across all tested pathways. For display, the four most significant pathways for each set were grouped when they shared most of their genes (at least 70% of the smaller pathway’s genes), and each group is shown by its most significant pathway (**Fig. 4E**).

#### Identifying sensitive STAT seqlets and enriched motifs

To identify seqlets that depend on a specific signaling marker, we compared the positive seqlets of the signaling-informed model with seqlets called from the inference-time ablations (see **Model ablation experiments**), using the same seqlet-calling procedure (see **Seqlet calling and STAT motif annotation**). A seqlet was considered lost when a marker was set to zero if no seqlet from the ablated attributions overlapped it by at least 1 bp in the same gene condition pair. A seqlet was considered lost specific to a marker if it was lost when that marker was set to zero but retained when each of the other two markers was set to zero. For each condition and marker, we calculated the percentage of all positive seqlets, and of STAT seqlets, that were lost specific to that marker, pooling seen and unseen genes (**Fig. 6B**).

For motif analysis, we defined four groups of signal-dependent STAT seqlets: IL-6 seqlets lost only under p-STAT3, IFN seqlets lost only under p-STAT1, TNF seqlets lost only under p65 and p-p38, and IL-10 seqlets lost only under p-STAT3. Because seqlets are called separately in each condition, seqlets from different groups were treated as the same seqlet if their best STAT motif hits overlapped by at least 1 bp in the same gene, and overlapping hits were merged into a single seqlet. Only seqlets belonging to a single group were analyzed. For each seqlet, we took the 41bp of mm10 sequence centered on the best STAT motif hit.

Known motifs enriched in each group were identified with HOMER^31^ (v5.1), using each group’s seqlets as the target and the seqlets of the other three groups as the background with the HOMER vertebrate known-motif collection. Motifs with a Benjamini-Hochberg adjusted ***p*** < **0.05** were considered enriched. To measure how close each enriched motif lies to the STAT seqlet, we scanned all seqlets with HOMER’s known motif threshold on both strands and computed, for each motif, the median distance between the motif center and the center of the STAT motif hit across seqlets carrying that motif. The same scan gave the percentage of seqlets in each group carrying selected motifs.

## Declaration of generative AI and AI-assisted technologies in the manuscript preparation process

During the preparation of this work, the authors used ChatGPT and Claude to assist with text editing and clarity. The authors reviewed and edited the output as needed and take full responsibility for the content of the published article.

