## Supplemental Figures for "A signaling-informed sequence-to-function model predicts STAT-specific regulatory logic"

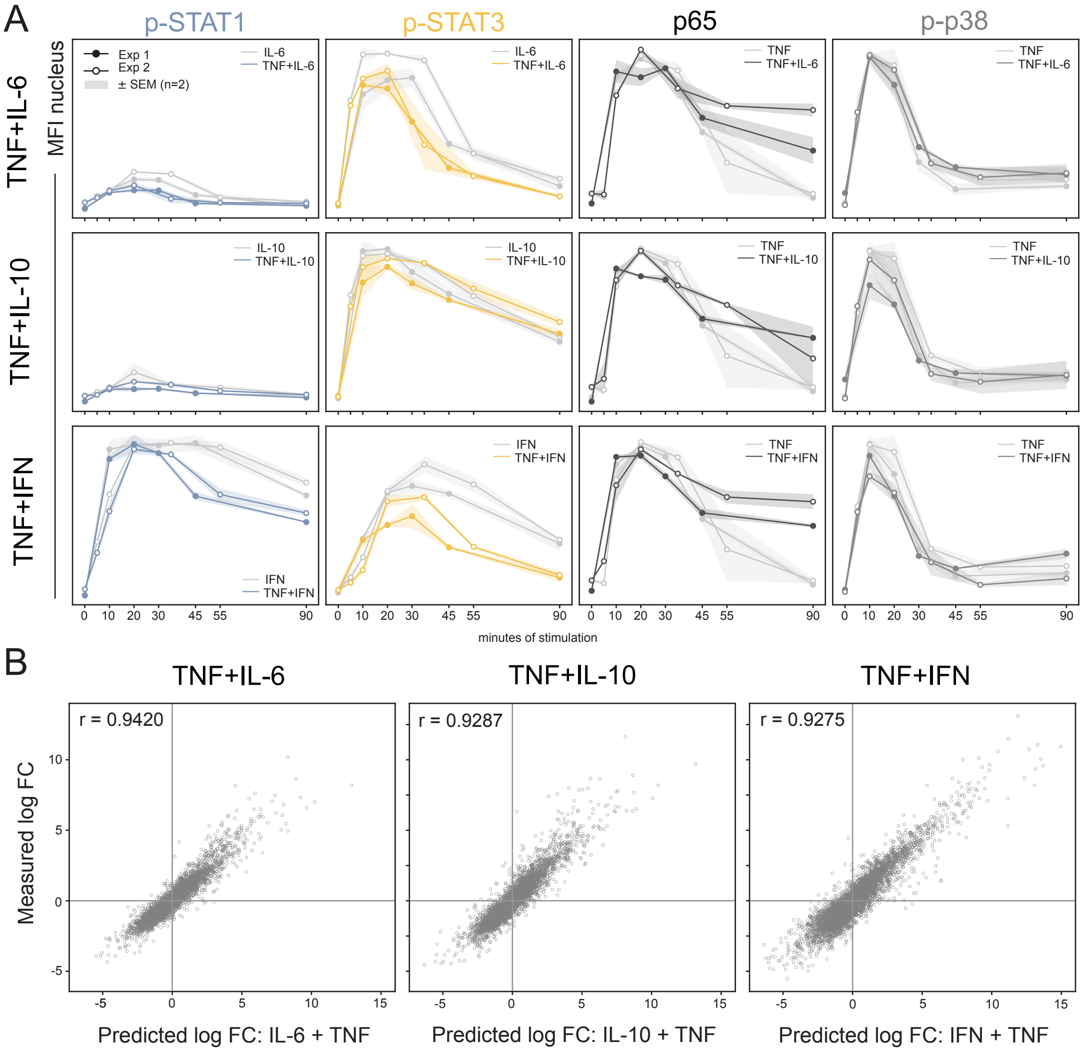



**Figure S1: TNF effects on signaling and gene expression are largely additive.** (a) Nuclear intensity levels after stimulation with each cytokine plus TNF (colored), compared with the single stimulus that drives each marker (grey): the cytokine alone for p-STAT1 and p-STAT3, and TNF alone for p65 and p-p38. Each point is the mode of the single-cell intensity, averaged over two replicates per experiment. Closed and open circles are two independent experiments, and shading shows standard error of the mean. (b) Measured log2 fold change of each DEG after costimulation versus the fold change expected if the two stimuli acted additively (the cytokine’s log2 fold change plus TNF’s). Points near the diagonal behave additively. r is the Pearson correlation.

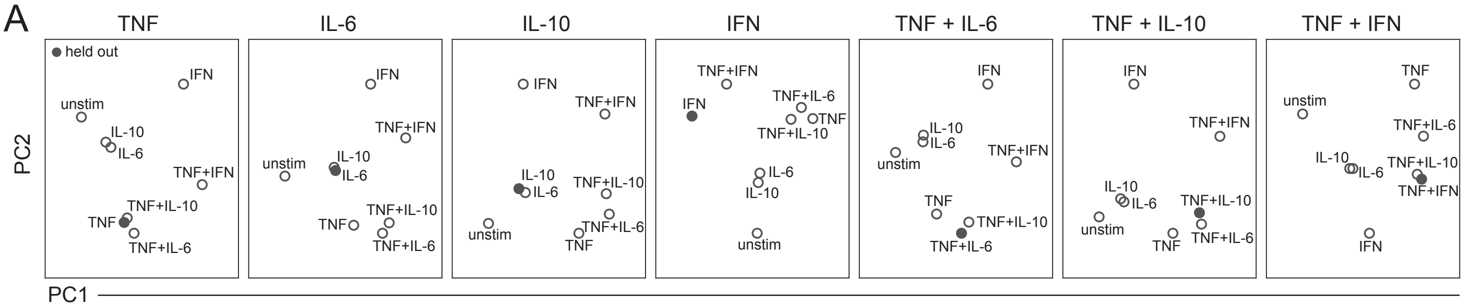


**Figure S2: Signaling embeddings reflect shared pathway activity.** (a) PCA of the signaling embeddings from each model (one panel per held-out condition). Each point is one of the seven cytokine conditions or the unstimulated control. The filled in circle is the held-out condition, which the model did not see during training. PCA was computed separately for each model, so axis directions are not comparable across panels.

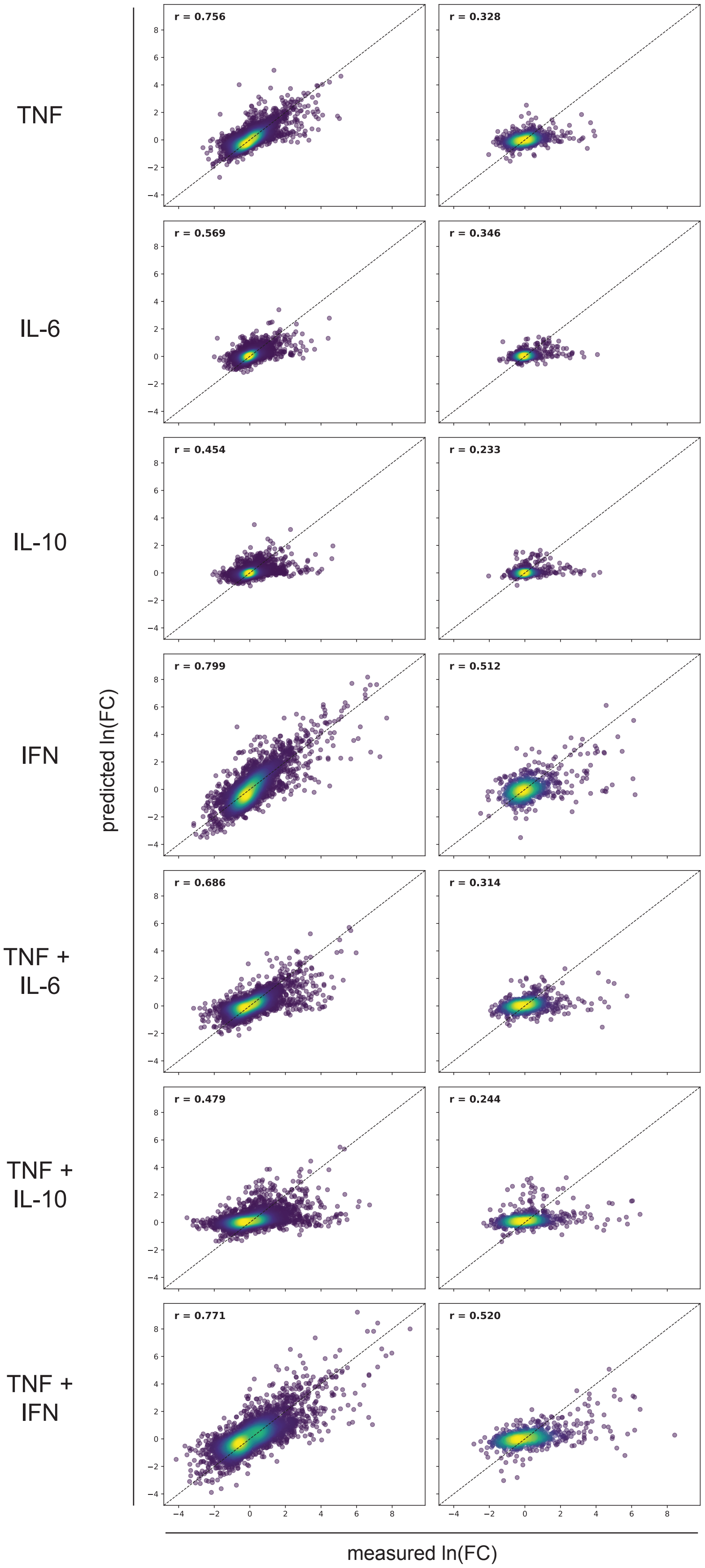


**Figure S3: Signaling-informed model predicts fold changes in unseen conditions.** Measured versus predicted lnFC for DEGs from the signaling-informed S2F model. Each row shows predictions for the labeled cytokine condition using a model trained with that condition held out. The left and right columns shows genes with sequences seen and unseen during training, respectively. Each point is a gene, colored by point density, and the Pearson correlation is calculated across genes.

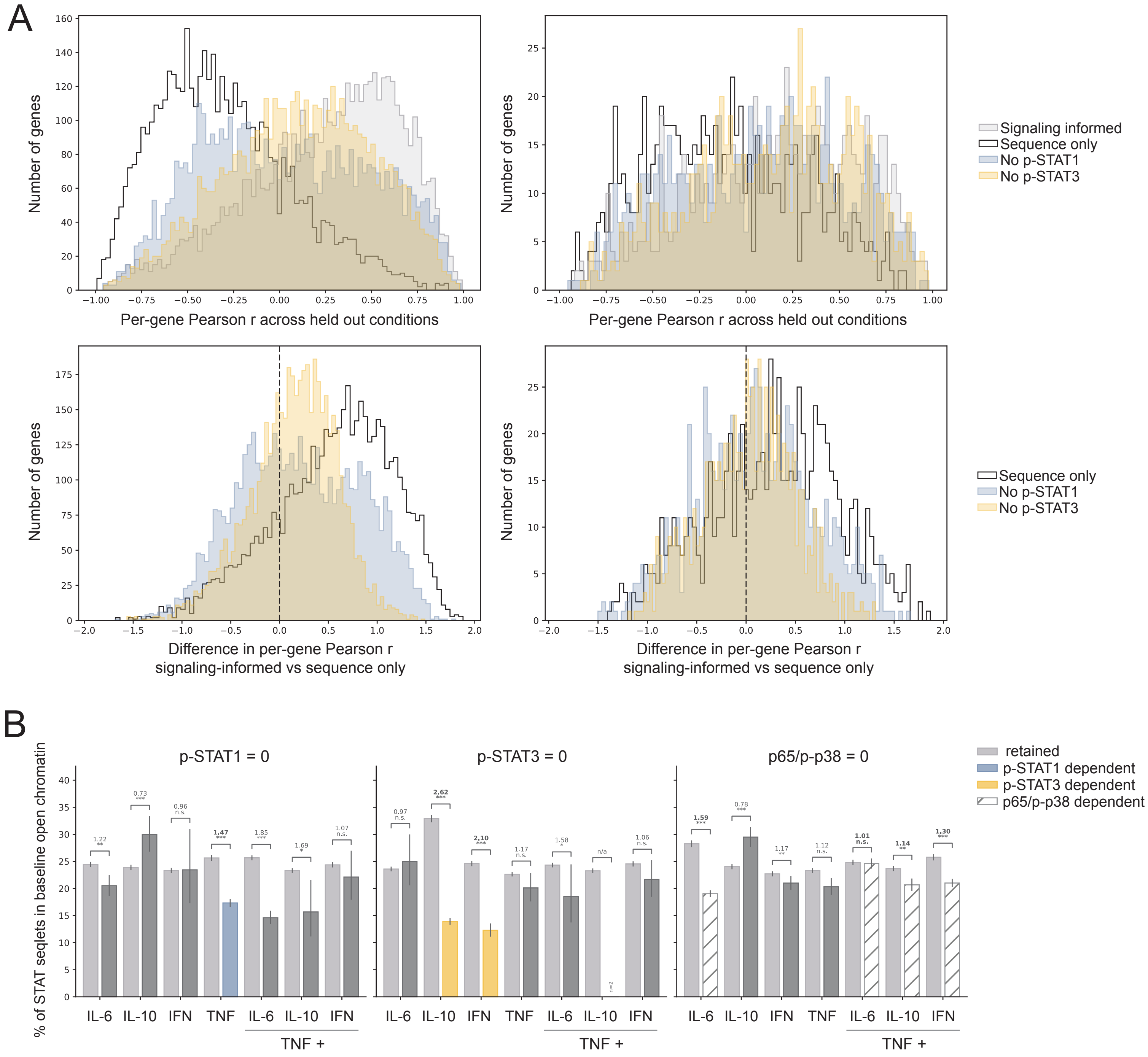


**Figure S4: Effects of signaling ablations on gene predictions and STAT seqlets.** (a) (Top) Distribution of per-gene Pearson r between the measured and predicted lnFC across the seven held out conditions, for DEGs whose sequences were seen (left) and unseen (right) during training. Predictions are shown for the signaling-informed model (grey), a sequence only version of the model (black outline), a model trained without p-STAT1 input (blue), and a model trained without p-STAT3 input (yellow). (Bottom) Distribution of per-gene change in performance ($\Delta r$ = signaling-informed minus ablated model), for the genes from the top row. Positive values are genes whose predictions across conditions improve when signaling information is included. (b) Percentage of STAT seqlets that overlap open chromatin64 in untreated macrophages, for seqlets that are retained (light grey) versus lost (dark grey) specifically when one signaling input is set to zero, colored bars mark the driving signal. Each panel shows one signaling ablation, and each pair of bars is one signaling condition. The number above each pair is the odds ratio that a retained seqlet is in open chromatin compared with a dependent seqlet. It is calculated between only seqlets of similar attribution strength and distance from the TSS, since open chromatin is concentrated near promoters.
